# Choosing ensemble size and length for unbiased molecular dynamics simulation

**DOI:** 10.64898/2026.11.30.770274

**Authors:** Jeffy Jeffy, Hudson J Zawodzinski, Peter M. Kasson

## Abstract

Molecular dynamics simulation has demonstrated remarkable power in quantitatively estimating protein conformational dynamics and equilibria. However, parameters such as starting structures, number, and length of simulations can influence the quality of these statistical estimates. In practice, such choices are often based on convenience or computational feasibility rather than statistical or physical logic. AI methods for structure estimation further complicate this decision by introducing additional options. To address this challenge, we systematically compare sampling choices across a broad set of proteins. We assess how choice of starting structures, number, and length of simulations affect exploration of conformational space and reproduction of spectroscopic data. Our results show that ensemble-based sampling outperforms single simulation trajectories in these simulation tasks for most targets. We develop statistical measures to quantify the number and length of ensemble members required to reach convergence – typically 5-25 members, depending on the task and whether identical or different starting conformations are used. Single and multiple AI-generated starting structures give similar fidelity in reproducing spectroscopic observables. However, multiple starting structures yield a broader sampling of conformational space. Based on these results, we provide a protocol, quantitative metrics, and template code for dynamically adjusting ensemble size and simulation length to rigorously sample conformational space using unbiased trajectories.

## Introduction

Molecular dynamics(MD) simulation has found broad application to probe biomolecular mechanics,^1^ including protein folding pathways^2^, enzyme mechanics^3^, dynamics of membrane proteins^4^ and disordered proteins.^5^ With improved computational hardware^6,7^ and the ability to leverage both experimentally determined and predicted protein structures,^8^ MD has the capability to quantitatively explain experimental data and make robust prospective predictions.^1^ Since MD simulations sample or approximate statistical mechanical ensembles, the potential for quantitative estimates raises important questions regarding sampling choices and robust statistical uncertainty estimates.^9^

The ergodic hypothesis of statistical mechanics states that an ensemble average of all possible microstates of the system is equal to the time average of the system over a sufficiently long period of time.^10^ In simulation, sufficiently long MD is assumed to sample all configurations needed to calculate a thermodynamic property of interest. In practice however, simulations typically fail to reach ergodicity either because of ruggedness of the free-energy landscape or chaotic behavior of the system^11,12^, such that a “sufficiently long period of time” could in extreme cases be longer than the age of the universe. Non-ergodicity is frequently addressed by using multiple simulation trajectories to explore a wider conformational space,^13,14^ such that the ensemble and time average of the trajectory ensemble better approximates the system ensemble average. However, this raises two challenges: although multiple shorter trajectories have been shown to yield better sampling and prediction of experimental observables than a single long trajectory in many cases^13,15,16^, some slow motions require a certain length to sample and can be poorly estimated by too-short simulations.^2,17^ Prior work has tended to demonstrate these two considerations for particular systems of interest rather than benchmarking against a broad set of examples to derive protocols and statistical measures for sampling.

The rise of deep-learning methods for predicting protein structure and conformational ensembles has introduced an additional dimension to MD sampling: how best to select starting conformations. Here, we consider two cases for ensemble simulation: identical conformations corresponding to a prediction of the low-free-energy state or non-identical conformations corresponding to a predicted conformational ensemble. We use AlphaFold 3 (AF3)^18^ as representative of single-structure prediction and BioEmu-1^19^ as representative of conformational ensemble prediction, although there are a wide variety of methods developed for each.^20,21^ Bioemu-1 was explicitly designed to provide starting points for further simulation, molecular dynamics or otherwise.^19,22,23^ We use single AlphaFold structures and sampled Bioemu-1 conformations in order to compare the two strategies broadly rather than the two tools explicitly.

Although the optimal MD sampling method will depend on the desired estimation task, we identify three broad archetypes: sampling from a Boltzmann-weighted ensemble, sampling rare states, and predicting conformational dynamics. In this work, we use sampling of conformational diversity and reproducing NMR observables as quantifiable tasks that report on these archetypes. Conformational diversity is evaluated as directional ε-overlap using pairwise RMSD as discussed below. The chosen NMR observables are R_1_, R_2_, and ^1^H-^15^N-NOE (Het-NOE) measurements deposited for a number of proteins in the Biological Magnetic Resonance Bank (BMRB).^24^ R_1_ reports on spin-lattice relaxation and R_2_ on spin-spin relaxation^25^; together, they provide estimates of global tumbling and local backbone motion timescales.^26^ Het-NOE is the transfer of nuclear spin polarization from backbone amide ^1^H to ^15^N through dipole-dipole cross relaxations^25^. It is a direct indicator of rigid and flexible regions of the proteins.^26,27^ All three measurements report on picosecond-nanosecond motions averaged over the ensemble.^28^ Thus, MD prediction of these measurements reports on how choice of starting structures, length, and number of simulations affect estimates of conformational dynamics.

Here, we perform a systematic comparison of how choice of unbiased sampling parameters affects the above experimental and conformational measurables. We then construct a template protocol to incorporate best practices that can be further optimized based on knowledge of the target.

## Benchmarking results

We randomly selected 10 proteins each from the UniProt50^29^ and BMRB databases for evaluation (Table S1). Experimental comparisons were performed on the proteins from BMRB since most UniProt proteins do not have such data available. Conformational ensembles were initialized either with BioEmu (50 initial structures, filtered according to BioEmu protocol, https://github.com/microsoft/bioemu, to yield one conformation per replica) or AlphaFold3 (1 structure used for 10 replicas). Conformational ensembles were simulated for 100ns per trajectory and compared against a single long simulation starting from the AF3-predicted structure (1 µs, chosen to match the aggregate AF3-initialized conformational ensemble). The three sampling approaches (Fig. 1) were assessed by computing ε-overlap of pairwise RMSD between snapshots to test exploration of conformational space, and predicted R_1_ R_2_, and Het-NOE to assess conformational dynamics and equilibria. Agreement between predicted and experimentally measured values was evaluated with Pearson’s correlation coefficient.

**Figure 1.**
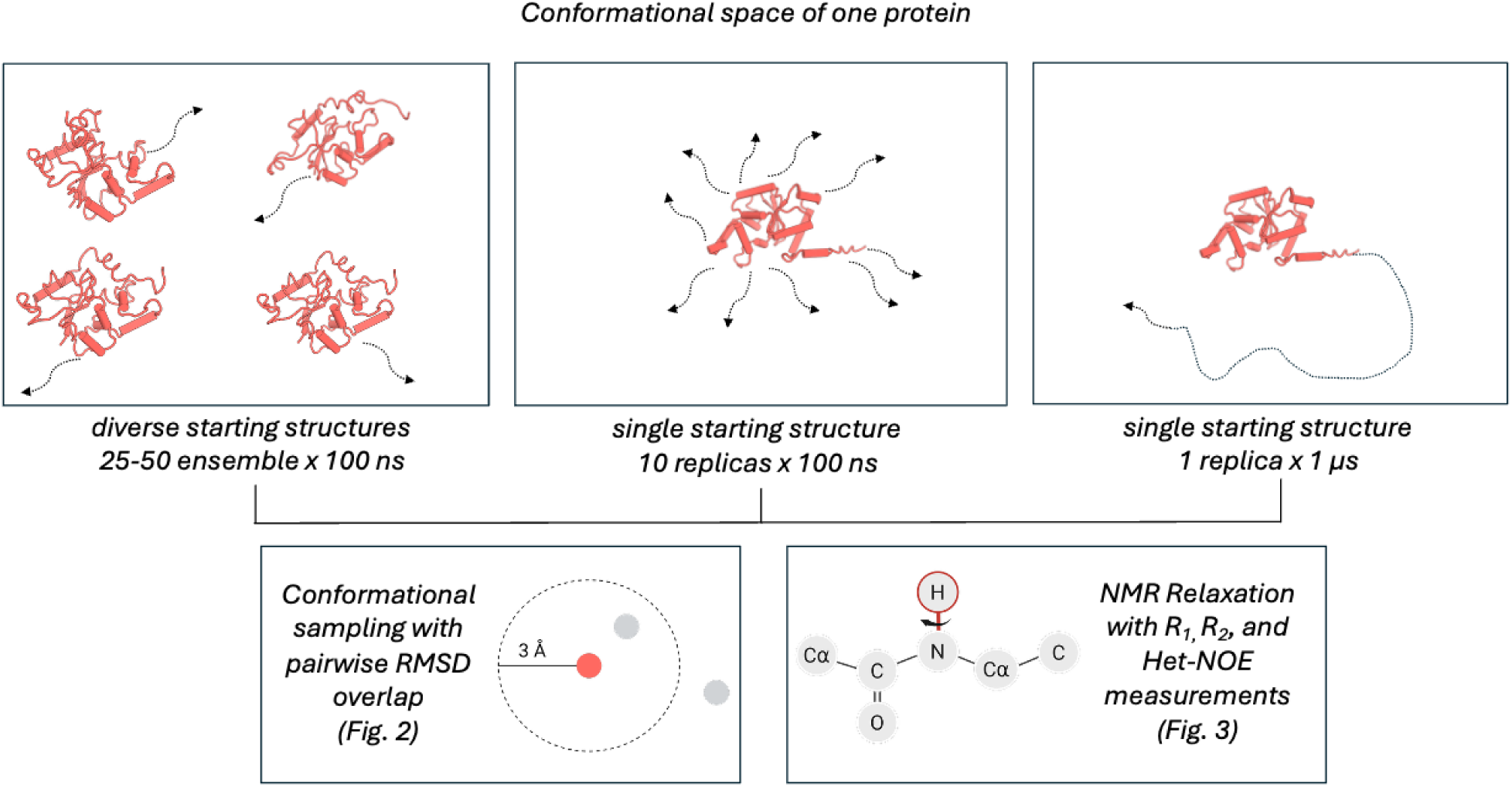
Schema of sampling schemes. Each protein was simulated three ways: ensembles from multiple starting conformations, ensembles using identical starting conformations, and a single long simulation from the same starting conformation. The results were evaluated via overlap in RMSD space and, for proteins from the BMRB, agreement between predicted and measured NMR parameters.

Overlap in conformational sampling was assessed quantitatively by ε-overlap in RMSD space and visually by manifold embedding (Fig. 2). Pairwise backbone RMSD values were calculated between 2000 evenly spaced snapshots per ensemble for each protein. ε-overlap was measured directly using RMSD values, where overlap is defined as the fraction of snapshots in ensemble X within ε=3 Å of the nearest snapshot in ensemble Y. Snapshots were also co-embedded using UMAP^30^ into a 2-manifold for visualization (Fig. 2a-b). The ε-overlap analysis between BioEmu-initialized ensembles, AF3-initialized ensembles, and single trajectories shows BioEmu-initialized ensembles to yield the widest sampling of conformational space, followed by AF3-initialized ensembles, and last the single trajectories (Fig. 2c-e). The single trajectories’ limited coverage is consistent with prior work on aleatoric uncertainty.^31^ The ensemble advantage holds across most proteins, with three exceptions where the single trajectory explores conformational space that short trajectories do not. These cases are discussed below. Proteins sampled from Uniprot are discussed in Fig. S1; of these 10 proteins, 9 contained substantial disordered regions, associated with low-confidence structural prediction, and are likely under-sampled. The tenth was a well-structured protein and showed results consistent with the BMRB targets.

**Figure 2.**
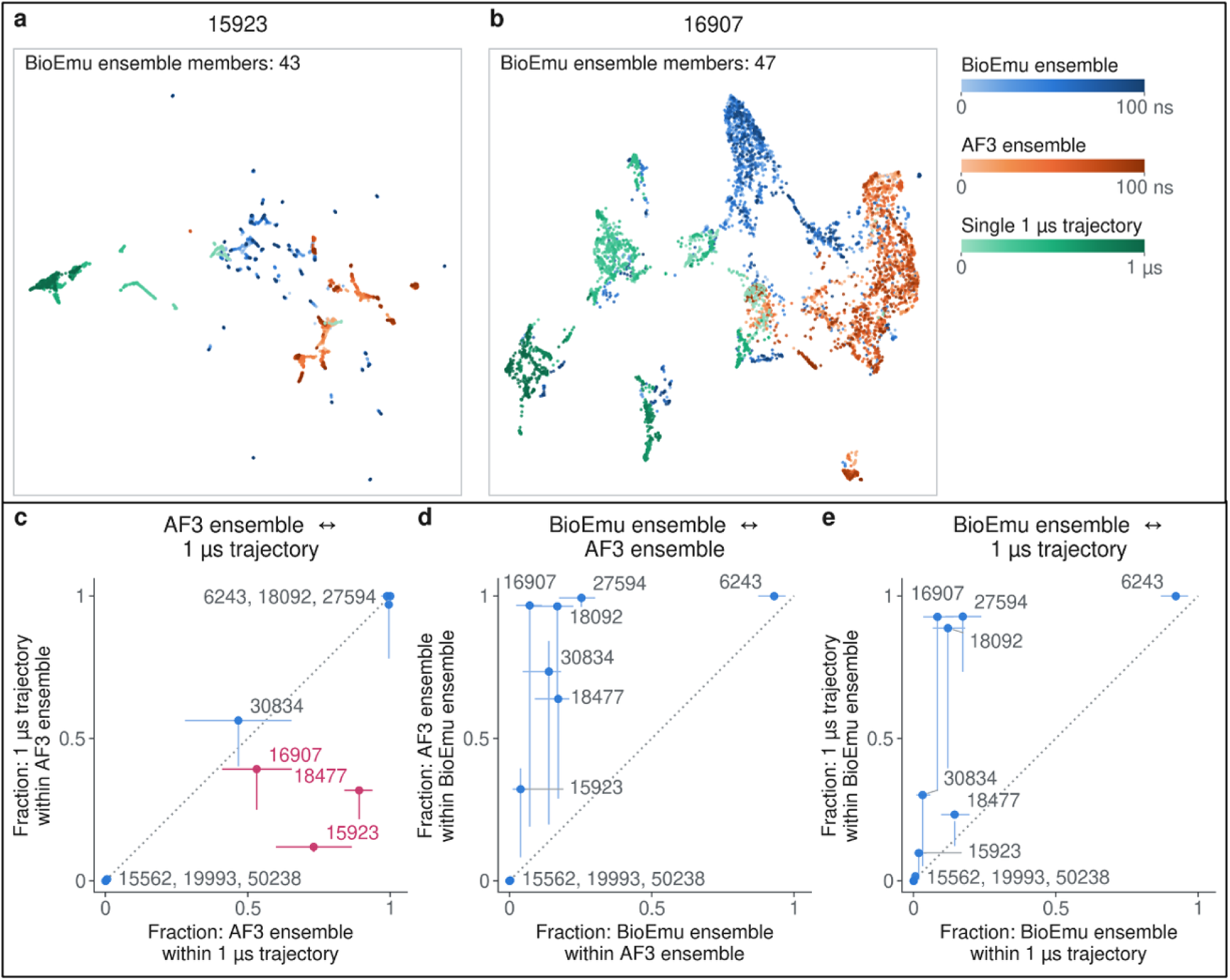
**Conformational sampling obtained from different ensemble-simulation protocols**. Plotted in panels a-b are manifold co-embeddings of all simulation snapshots for each of two proteins, the Ca2+-binding protein S100B (panel a, BMRB ID 15923) and the influenza hemagglutinin fusion peptide (panel b, BMRB ID 16907). ε-overlap in RMSD space is quantified in panels c-e for each BMRB protein tested, where scatter plots show the fraction of snapshots from each ensemble within 3 Å of a snapshot from another. Lines represent bootstrapped uncertainty intervals as described in the Methods. On average, BioEmu-initialized ensembles yield broader sampling of conformational space. This is preserved when BioEmu-initialized snapshots are downsampled to match the simulation time of the AF3-initialized ensembles (Fig. S2).

The three proteins where a single trajectory yielded conformational sampling that was not a clear subset of the ensemble sampling appear to do so for different reasons. Ca (2+)-bound rat S100B (BMRB: 15923) and C-terminal globular domain of oligosaccharyltransferase from Archaeoglobus fulgidus (BMRB: 18477), and the influenza hemagglutinin fusion peptide (BMRB: 16907) sampled a wider conformational space in a 1µs single trajectory than in 10×100ns AF3 ensemble simulations (Fig.1c). For S100B, only 29% of the single trajectory’s space was explored by the AF3-initialized ensembles; while 80% of the ensemble’s snapshots were within 3 Å of single trajectory snapshots. Extending the AF3-initialized ensemble simulations to 1 µs each yields a wider conformational space exploration than the single trajectory. Only 32% of snapshots sampled in a 10×1µs ensemble were explored by the single trajectory, whereas 98% of the single trajectory was covered by the longer ensemble. The additional conformational space explored by the 1µs trajectory revealed a slow relaxation timescale in this protein that the 100ns simulations were too short to sample, necessitating longer ensemble simulation. The hemagglutinin fusion peptide showed a similar pattern to S100B: 50% of the AF3-initialized ensemble snapshots were covered by the single µs-length trajectory, while 29% of the µs-length trajectory snapshots were covered by the AF3-initialized ensemble. When the ensemble was extended to 10×1µs, 46% of the new ensemble was covered by the µs-length trajectory while 89% of the single trajectory was covered by the new ensemble. Oligosaccharyltransferase demonstrated what is likely a rare conformational transition with a slow relaxation timescale: when the AF3-initialized ensemble was extended to 10×1µs, 71% of the resulting snapshots overlapped with the 1×1µs snapshots, and 54% of the 1×1µs simulation’s snapshots overlapped with the 10×1µs snapshots. This suggests that over the 11 microsecond-long trajectories, one underwent a rare conformational transition that was not well sampled by the others. This suggests that more extensive simulation is likely required to fully sample the conformational landscape for this protein. In both cases, the longer simulations served as a diagnostic tool to probe either slow relaxation or identify metastable basins.

The ensemble methods significantly (p≤0.005) outperformed single long trajectories in predicting Het-NOE and R_2_, but not significantly so for R_1_ (p=0.216; Fig. 3). The small sample size and moderate effect sizes were not sufficiently powered for subgroup analyses between BioEmu-initialized and AF3-initialized ensembles. In absolute terms, Het-NOE was predicted with the greatest accuracy (median Pearson r of 0.79 for BioEmu-initialized ensembles, 0.79 for AF3-initialized ensembles, and 0.62 for a single 1µs simulation). Het-NOE reports on protein flexibility and dynamics^26^, which is consistent with a diverse starting set sampling a wider range of backbone parameters. While all three sampling choices are comparable for R_1_, AF3-initialized ensembles reproduce R_2_ with higher accuracy (median Pearson r of 0.65) than BioEmu-initialized ensemble and the 1µs simulation. Overall, both R_1_ and R_2_ were challenging observables to predict accurately across all methods.

**Figure 3.**
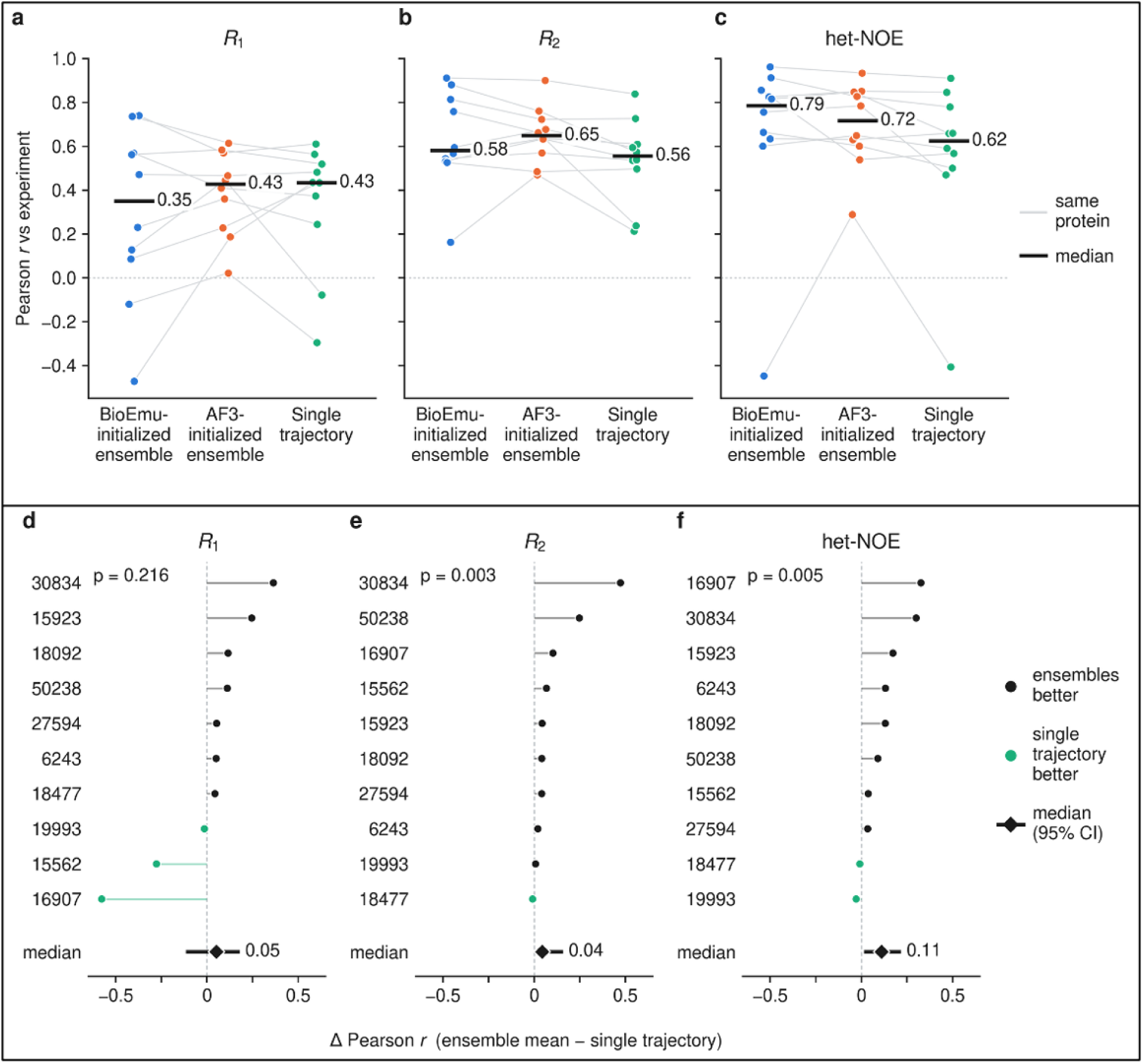
**Prediction of NMR observables**. Pearson correlation coefficients are plotted between calculated R_1_ (panel a), R_2_ (panel b), and het-NOE (panel c) values and the observed ones. Dots represent individual measurements, and horizontal lines denote median values over all proteins simulated from the BMRB database. Ensemble simulations are compared to single-replica simulations for the same data in panels (d-f), where lollipops represent relative performance of the approaches. Ensemble simulations significantly outperformed single-replica simulations for R_2_ (p=0.003) and het-NOE (p=0.005) and non-significantly outperformed for R_1_ (p=0.216). All methods performed best on het-NOE prediction and worst on R_1_ prediction (for BioEmu-initialized ensembles the latter was dominated by poor performance on membrane proteins).

One potential confounder in our analyses is that BioEmu-initialized ensembles contained more members than the AF3-initialized ensembles tested. To control for this and examine convergence more broadly, we performed dropout sensitivity analysis (Fig. 4). Performance on all three NMR-based tasks was assessed as a function of the number of 100-ns simulations included in the ensemble, computed over 100 randomly selected subsets per ensemble size. In all three cases, the performance trend (AF3-initialized better or BioEmu-initialized better) was present at n=10 simulations per ensemble, so the differences cannot be attributed to ensemble size. We also assessed performance convergence as the ensemble size when ≥95% of random subsets have computed r-values within r_mean_ +/− r_se_, where r_mean_ and r_se_ represent the mean and standard error of r-values when all simulations are included. AF3-initialized ensembles with identical starting structures converged with a median of 5.5 ensemble members, whereas BioEmu-initialized ensembles with different starting structures converged with a median of 15 ensemble members. This result is intuitively expected, and it also supports the common practice of desiring 5 simulation replicas to estimate an ensemble distribution.^14^ Convergence will obviously depend on the target simulated and the experimental metric used. Across the three experimental observables tested and both ensemble initialization methods, 95% convergence to the full ensemble required from 3 (7 for multi-structure initialization) to 15 ensemble members depending on the task and protein (Fig. 4b).

**Figure 4:**
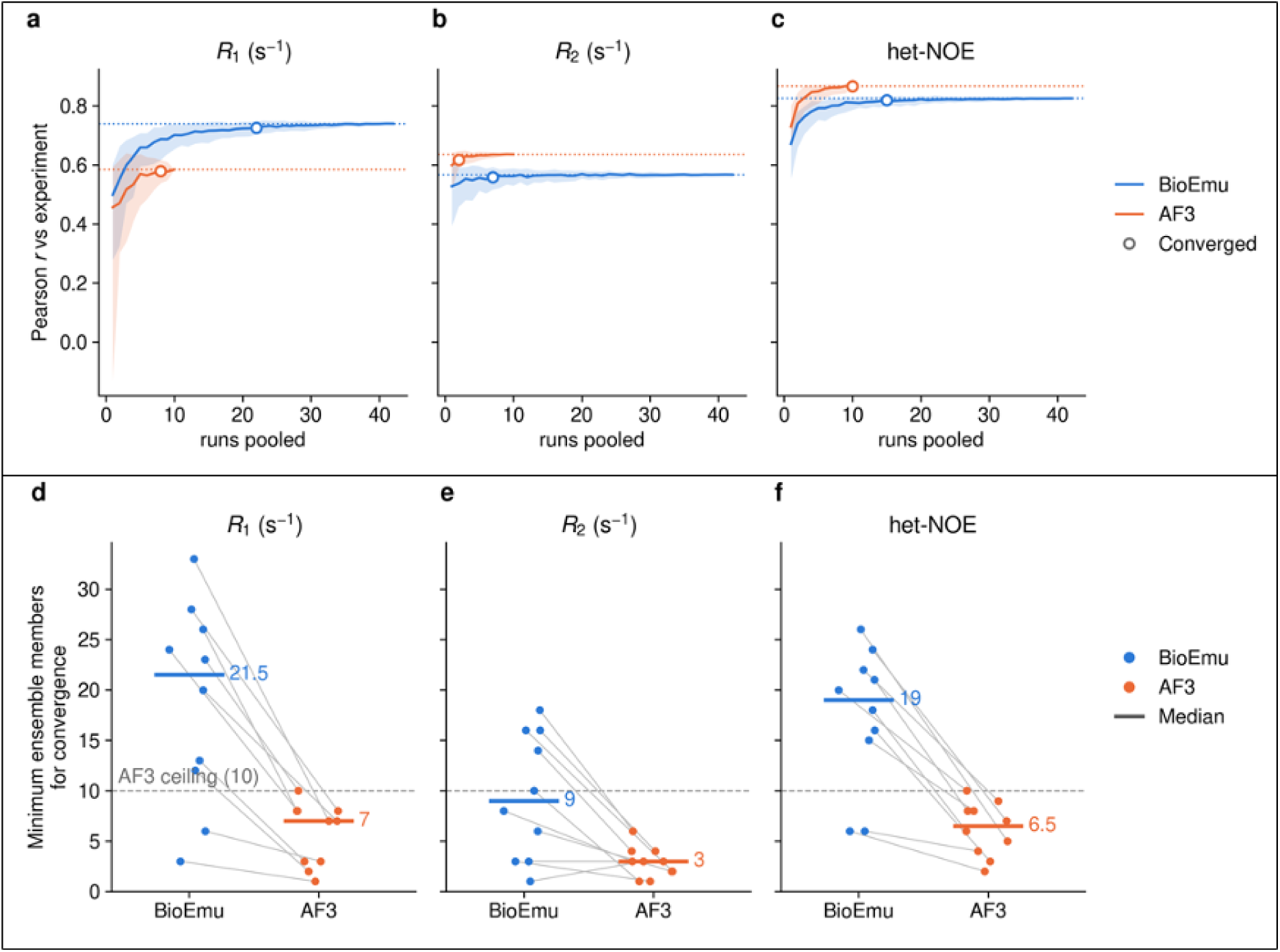
**Convergence as a function of ensemble size**. Plotted in panels a-c are median Pearson r-values for NMR observables R1 (a), R2 (b), and het-NOE (c) as a function of ensemble size for a representative protein (oligosaccharyltransferase, BMRB: 18477). Shaded lines indicate 80% confidence intervals, and convergence is indicated by open circles. Values for the full ensemble are indicated with dotted lines. Convergence is defined as ≥95% of random subsamples falling within the standard error of the full-ensemble r-value. Panels d-f plot convergence of Pearson r-values for all proteins tested. Solid lines denote the median number of ensemble members needed to reach convergence for each ensemble type. The median size required for convergence varied with prediction task, ensemble initialization, and protein target but was at least 2 for AF3-initialized ensemble and 7 for BioEmu-initialized ensembles. Values for BioEmu-initialized ensembles are plotted in blue throughout and AF3-initialized ensembles in orange.

The randomly selected BMRB evaluation set included a variety of protein types, making it a broad survey of performance. In addition to classically ordered proteins (BMRB ID: 18477, 6243, 18902, 15562), there were two membrane proteins solved in DPC micelles (BMRB ID: 16907, 30834) and two proteins with substantial disordered regions (BMRB ID: 50238, 19993). The generic simulation protocol used here did not explicitly account for membranes or binding partners (BMRB ID: 15923, 27594), and BioEmu was also not trained on membrane proteins.^19^ So in these cases lower performance is to be expected, but we felt an unbiased random set of proteins with a single simulation protocol provides a simple evaluation starting point. Overall, BioEmu– and AF3-initialized ensembles reproduce experimental data with higher accuracy than a longer simulation for ordered monomeric proteins. BioEmu-initialized ensembles have higher accuracy at predicting experimental observables for disordered proteins than either a single simulation or an ensemble of AF3-initialized simulations. This study does not explicitly evaluate whether the difference is due to the multi-structure initialization or the particular prediction method. AF3-initialized ensembles outperform BioEmu-initialized ones for membrane-bound as well as hetero-oligomeric proteins, which could be attributed to implicit predictions of a binding partner by AF3^32^. Subgroup analyses of these different protein sets are shown in Figs. S3-S6.

## Template Protocol

Based on our evaluation results, we have designed a template protocol for ensemble simulation. This template protocol (listed below and schematized in Fig. 5) incorporates statistical tests for simulation replica length and number and provides a starting point for target-specific and task-specific optimization. We provide basic code to perform these operations at https://github.com/kassonlab/ensemble-chooser.

**Figure 5.**
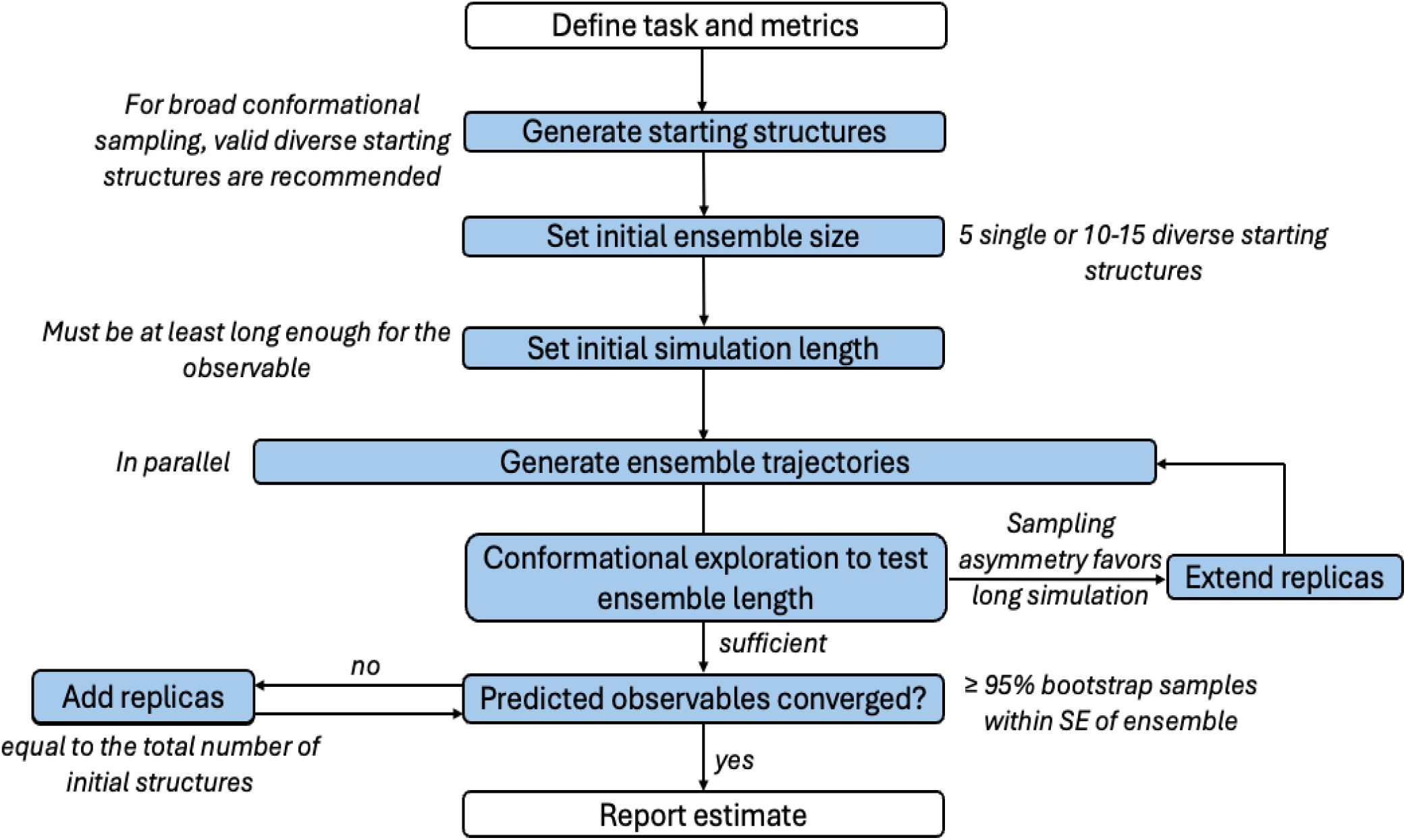
**Schema of ensemble simulation protocol**.

**Step 0.** *Specify the goal of simulation and the evaluation metrics.* Key questions include a) whether the goal involves conformational diversity, rare states, or equilibrium ensemble estimation; b) the anticipated timescales involved for the target of interest; c) simulated environment or co-factors; and d) experimental observables and associated timescales or biases.

**Step 1.** *Generate starting structures.* For equilibrium properties of biomolecules that have a single well-ordered structure, initializing ensembles from a single starting structure is appropriate. If the target is multi-structured or the goal is to sample conformational diversity, then multiple starting structures are appropriate (Fig. 2).

Experimentally derived and computationally predicted structures should also be treated differently, with attention to the strengths, weakness, and systematic biases of the particular method used. For simulation with GROMACS, we used the GROMACS tools pdb2gmx, solvate, and genion to prepare starting systems from AF3 or Bioemu output. **Step 2.** *Set initial ensemble size.* We recommend ideally 10 but at least 5 replicas if a single starting structure is used and at least 10-15 if multiple starting structures are used (Fig. 4). In some cases, 5 replicas are sufficient to achieve convergence, but robust assessment of convergence is facilitated by a larger sample.

**Step 3.** *Set initial simulation length.* The initial runtime of each replica must be greater than the mean transition path time^33,34^ for the processes of interest. Here, we have used 100ns, but if there are known slow transitions (different from infrequent transitions) this should be adjusted based on physical knowledge of the system. One key aspect of this protocol is dividing ensembles between a number of shorter replicas and a single long simulation. We recommend either 1) splitting the compute budget evenly so the single simulation length is equal to the replica timescale x the number of replicas or 2) setting the single simulation length to an order of magnitude greater than the replica length. The long simulation is used as a diagnostic for slow relaxation processes that require the replicas to be extended, see below.

**Step 4.** Compute simulation trajectories.

***Step 5.*** *Test and correct ensemble length.* Test the ε-overlap of the single long simulation with the candidate ensemble. We provide code to do this. If the bootstrap estimates of overlap show a significantly greater percentage of long simulation snapshots not covered by the ε-shell around the ensemble snapshots than the reverse overlap calculation, extend the simulation ensemble. The simplest choice of new length is to match the single long simulation length, although one could also iteratively test this threshold as the ensemble is extended. Overlap asymmetry is used here rather than a single overlap measure to account for highly chaotic cases where none of the trajectories substantially overlap. In such cases, ensemble size rather than timescale is limiting, see below.

**Step 6.** *Test and correct ensemble size convergence.* We provide two ways to assess ensemble size: one if experimental ground-truth data are available, and one if they are not. We demonstrate (Fig. 6) that estimators of convergence that use a large ensemble as a surrogate for ground-truth data yield an alternative convergence criterion that is not precisely equivalent but approximately similar across the three predicted NMR variables. This can be used when NMR data are not available. When ground-truth data are available (Fig. 4), convergence is declared when 95% of bootstrap subsamples reach convergence; in the absence of ground-truth data (Fig. 6), convergence is declared when 90% of residues have a standard error of estimation ≤10% of their mean value (see Methods). If convergence is not reached before the full ensemble size, increment the ensemble size by the initial value chosen in Step 2 and recompute.

**Figure 6.**
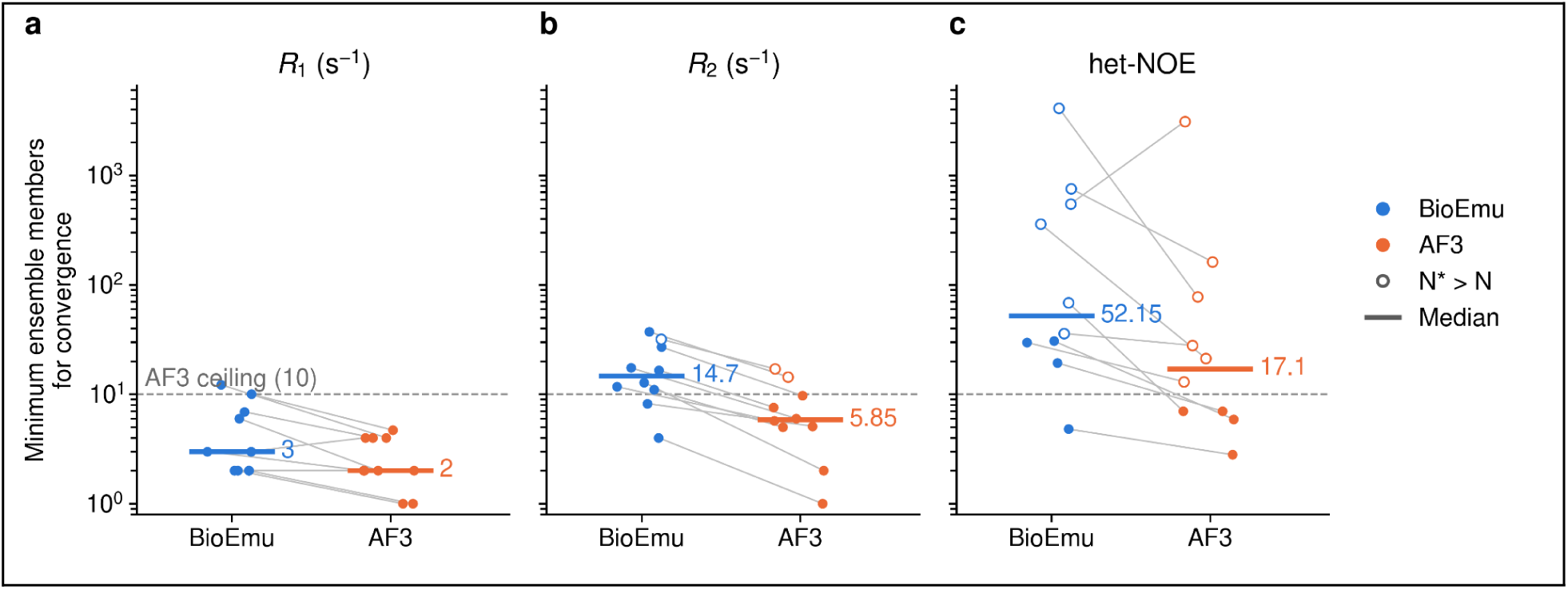
Convergence estimates using surrogates for ground-truth data. When ground-truth NMR data are not available, convergence can be estimated using a relative measure of sample standard error vs. sample mean as a convergence criterion (see Methods). This differs from the NMR-based convergence criteria (Fig.4), as this measures precision whereas the NMR-driven criterion includes a measure of accuracy. For estimates of het-NOE, a small fraction of residues drive high ensemble sizes required for convergence – if 80% of residues are required to converge instead of 90%, the median ensemble sizes required for het-NOE convergence drop from 52.2 and 17.1 to 19 and 8 for BioEmu-initialized and AF3-initialized ensembles respectively.

## Conclusions

Here we leverage a systematic comparison across randomly sampled proteins to address questions of ensemble simulation design, particularly choice of starting structures, length of simulation, and number of ensemble members. Our approach is designed for unbiased ensemble simulation, but the fundamental ideas here are applicable also to biased methods. Across our evaluation datasets, ensemble simulations were either equivalent to or outperformed the single long simulations for most targets in each evaluation performed. For the conformational diversity task, ensemble simulations yielded greater sampling in the majority of cases: the 3 targets where single simulations sampled a greater conformational diversity helped motivate a diagnostic procedure to determine the simulation timescale required for each ensemble member. Similarly, convergence analysis on the NMR observable tasks motivated a quantitative test to determine the required ensemble size. Based on these measures, we provide statistical tests and procedures to evaluate simulation length and ensemble size even in the absence of ground-truth NMR data.

Our choice of evaluation sets and simulation methods were chosen to be relatively general but may encode some biases. Random selection from BMRB biases towards proteins amenable to study by NMR, and the R_1_, R_2_, and het-NOE parameters report on dynamics attainable on the simulation timescales considered. Conformational sampling on proteins randomly selected from Uniprot50 is thus a less-biased set, although the NMR biases may also reflect a relevant weighting of interest in the field. Conversely separate efforts that focus on intrinsically disordered proteins^35^ likely offer interesting synergies and contrasts. The specific prediction accuracies and sampling trends reported here likely depend on force field^36,37^, temperature, and methods of structure generation.^21^ However, we contend that the overall trends are likely general: choice of a different force field among current state-of-the-art options or a different temperature within ambient ranges is unlikely to alter when ensembles initialized from multiple vs. single structures and ensembles vs. single long simulations yield better results. Variation among sources of starting structures–for example, NMR versus BioEmu versus subsampled AlphaFold as sources of multiple conformations–are less well defined. We nonetheless contend that the same overall trends will hold as found here. This work therefore offers a generalizable assessment as well as statistical tools and protocols for ensemble simulation.

## Methods

### Protein samples

All protein sequences were randomly selected using a Python script from NVIDIA’s ESM-2nv UniProt50 dataset^39^ (Accession ID: A0A0A0J3U8, A0A0J7JCP7, A0A067Q0E9, A0A023ED71, A0A023FZT8, A0A060C4D4, A0A060M6L6, A0A060Z1N5, A0A067EZ23, A0A094IWU4) and the BMRB database (BMRB IDs: 16907, 18477, 6243, 15923, 50238, 18092, 15562, 30834, 19993, 27594). Proteins with >2000 residues were excluded, and only entries with R_1_, R_2_, and Het-NOE data were sampled from BMRB.

### Conformational initialization

AlphaFold3^18^ structures were predicted using the webserver (March 2026 https://alphafoldserver.com/) with protein sequences as input, and the first structure (model 0) was used for all further simulations. BioEmu-1^19^ structures were predicted using v1.0 of the software with multiple sequence alignments generated using local installations of ColabFold (1.5.5)^40,41^ database and MMSeqs2 (master, December 5, 2025)^42^. 50 conformations were generated for each protein sequence using BioEmu-1; after removal of unphysical structures using default filtering parameters (https://github.com/microsoft/bioemu), between 25 and 50 conformations remained per sequence. All of these were simulated. The PDBFixer (1.12)^43^ Python library was used to add side chains to the ensembles, and the structures were minimized with OpenMM (8.5)^44^ before simulation setup.

### Simulation setup

Proteins were solvated in a cubic box with CHARMM modified TIP3P water, maintaining 1.2 nm minimum distance from the edge of the box, and neutralized with Na^+^/Cl^-^. Long range electrostatics were calculated with Particle Mesh Ewald^45^. A non-bonded cutoff of 1.2 nm was used with a force-switch^46^ from 1.0 nm, with no dispersion corrections. Hydrogen bonds were constrained using LINCS^47^. After NVT and NPT equilibration, temperature was maintained at 298K with a velocity-rescaling thermostat^48^ and pressure at 1 bar with isotropic stochastic rescaling^49^. All proteins were simulated in 2 fs time steps using GROMACS 2025.4^50,51^ and CHARMM36m (July 2022) force field^52^. BioEmu-initialized ensembles and AF3-initialized replicas were simulated for 100 ns each, and one additional AF3 replica was simulated for 1 µs per protein. The simulations were performed on the LUMI supercomputer using AMD “Milan” nodes.

### Conformational overlap

Conformational overlap was analyzed using 2000 snapshots per sampling strategy per protein, evenly spaced in time and spread across ensemble members. For AF3-initialized ensembles and the single long trajectory, this corresponds to 500-ps intervals. BioEmu-initialized ensembles were proportionally downsampled to avoid dominating the other two simulation methods due to longer aggregate simulation length. Aligned pairwise backbone RMSD was calculated to produce a 6000×6000 matrix per protein (2000 snapshots x 3 methods). Overlap is reported as follows: A ?⊂ B denotes the fraction of set A snapshots within 3 Å of the nearest set B snapshot, and B ?⊂ A denotes the fraction of set B snapshots within 3 Å of the nearest set A snapshot. ε was set to 3 Å to approximate an upper bound on thermal fluctuations within a conformational state. Uncertainty intervals were calculated using 90% confidence intervals for overlap calculations between 1000 bootstrap resamples of each ensemble A_i_ and B_j_, (A_i_ ?⊂ B_j_). The RMSD distance matrix was visualized with UMAP^30^ 2D manifold embeddings (n_neighbors = 50, min_dist = 0.05).

### Computing relaxation timescales for comparison to NMR

Relaxation analyses were performed on NH vectors extracted from the simulations after optimal superpositions of the C⍺ atoms against the first snapshot to remove the overall rotation (*τ*_c_) of the protein. Autocorrelation functions C_r_(*τ*)^53,54^ of these vectors were calculated as following for each residue *r*, using lag *τ* of 0-50ns, beyond which the function is noisy for the 100-ns ensemble simulations:

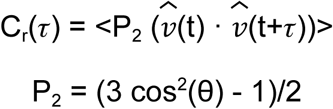

C(*τ*) values are calculated per residue and averaged over ensemble members for ensemble simulations. C(*τ*) is a function of both overall rotation and internal motion of the protein, but the superposition strips *τ*_c_ and must be calculated through experimental data as the low viscosity of TIP3P water in CHARMM underestimates this value^55^. We estimated *τ*_c_ for each protein with the experimental R_2_/R_1_ ratio^26^ by excluding residues with Het-NOE < 0.65 and iteratively excluding residues with chemical exchange until *τ*_c_ converged as previously proposed^56,57^.

C_r_(*τ*) is then updated with the overall tumbling as follows^53,56^:

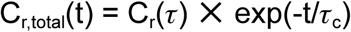

The spectral density function J_r_(ω) is computed as a Fourier transform on C_r,total_(t) over 0-50 ns^53^:

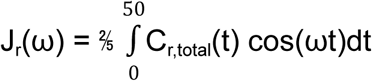

NMR relaxation parameters are calculated using J_r_(ω) for each residue *r* with the Larmor frequency of ^1^H (ωH) and ^15^N (ωN), where B_o_ is the experimental magnetic field (T) and γH and γN are the gyromagnetic ratios:

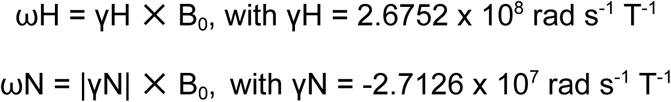

The spectral densities are converted to relaxation rates using the dipolar coupling constant d, which is a function of permeability of free space (μ_0_= 4π x 10^-7^ T^2^ m^3^ J^-1^), the reduced Planck’s constant ħ (1.05 x 10^-34^ J s), and the N-H bond length. The CSA coupling constant c is calculated with the Larmor frequency of ^15^N and the chemical shift anisotropy (Δσ).

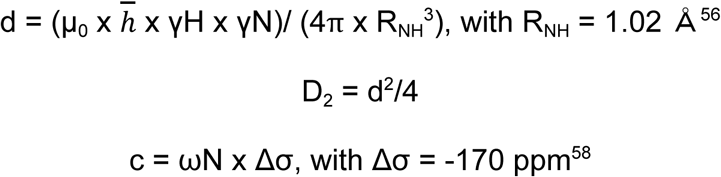

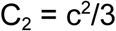

The relaxation parameters equations were defined as described below for each residue^59^:

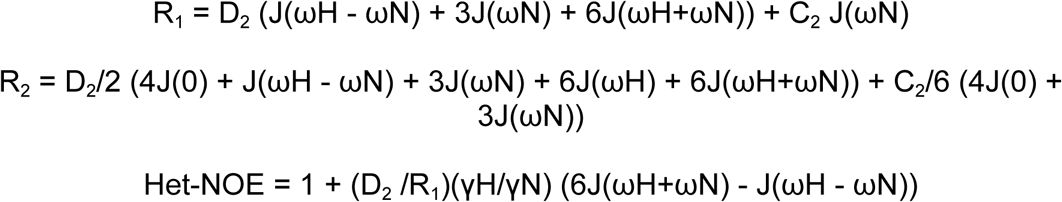

Pearson correlation coefficients were calculated between the experimental and predicted R_1_, R_2_, Het-NOE relaxation parameters and summarized as median values across proteins. Residues that were flagged as undergoing chemical exchange were excluded from R_2_ comparison because chemical exchange occurs on µs-ms timescales, beyond the 50 ns correlation window used here^28^.

### Dropout analysis

Dropout analysis was performed to identify the total number of ensemble members needed to converge predicted Pearson correlation coefficients. C_r_(*τ*) were pooled over all ensemble members to calculate the reference relaxation parameters at the original ensemble member count m. For each ensemble size 1..m-1, 100 subsets were drawn at random without replacement. Pearson r was considered converged when 95 of the 100 random subsets at a given size were within mean ± standard error values for the full ensemble. Standard error is calculated over residues as SE = (1-r^2^)/ sqrt (n_res_ –3), where the reference n is the number of residues after the exchange filter (n_res_).

### Convergence in the absence of ground-truth data

A precision-based heuristic for convergence is provided by estimating the ensemble size required for the sample standard error across ensemble members to be ≤ 10% of the sample mean. Since these estimates will change as the ensemble size increases, an estimated ensemble size >> the current one is not a precise number but rather an indication that more ensemble members should be added. We also provide code for Gelman-Rubin convergence testing^60^ using k-fold splits, although we find the relative standard error criterion to yield a simpler measure of convergence.

## Data availability

Simulation data have been deposited on Zenodo at doi:10.5281/zenodo.24209506, and code is available on Github at https://github.com/kassonlab/ensemble-chooser.

## Acknowledgements

Analytic methodology development was supported by NIH R01GM138444 in the United States, and ensemble simulations were supported by the Knut and Alice Wallenberg Foundation (KAW 2020.0209) in Sweden. Computational resources were provided by the National Academic Infrastructure for Supercomputing in Sweden (NAISS).

## Notes

### Competing Interest Statement

The authors have declared no competing interest.

