## Supporting Information for "Choosing ensemble size and length for unbiased molecular dynamics simulation"


| UniProt ID | BMRB ID | Entry Info | $\tau_c$ ±SD | Spectrometer Field (MHz) |
| --- | --- | --- | --- | --- |
| A4GCJ7 | 16907 | hemagglutinin fusion peptide (H1 subtype) at pH 7.4 | 8.23 ±0.04 | 600 |
| O30195 | 18477 | C-terminal globular domain of oligosaccharyltransferase | 11.61 ±0.08 | 600 |
| P00282 | 6243 | Protein Azurin from Pseudomonas aeruginosa | 9.12 ±0.05 | 600 |
| P04271 | 15923 | Ca2+-S100B | 10.44±0.07 | 600 |
| P61926 | 50238 | kinase Inhibitor alpha (PKIa) free state | 2.27±0.28 | 900 |
| P62498 | 18092 | N-terminal domain of human polypeptide chain release factor eRF1 | 10.94±0.08 | 600 |
| Q6XBY4 | 27594 | CsuC-CsuA/B complex | 15.2±0.19 | 800 |
| Q04773 | 15562 | S. cerevisiae PDCD5-like Protein Ymr074cp | 9.18±0.06 | 600 |
| Q14524 | 30834 | Nav1.5 DIV S3b-S4a paddle motif in DPC micelle | 8.00±0.18 | 800 |
| Q15046 | 19993 | Lysyl t-RNA synthetase 1-72 | 1.74±0.16 | 600 |

**Table S1. Proteins selected from the BMRB**.

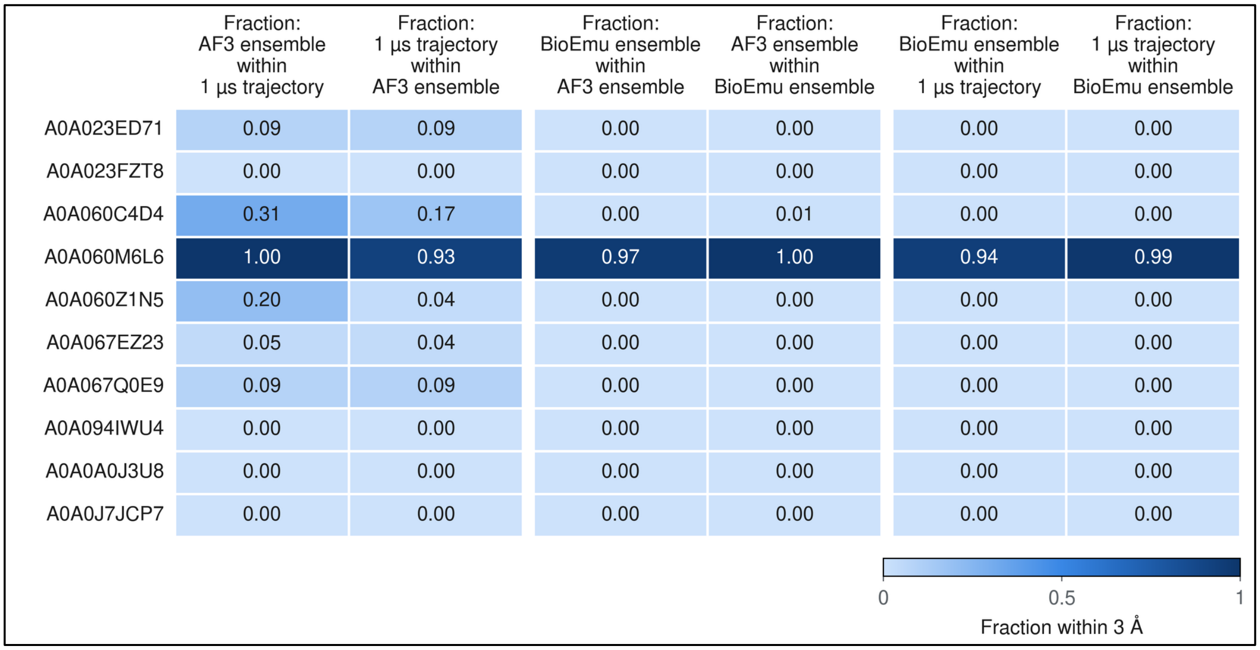

| | Fraction: AF3 ensemble within 1 µs trajectory | Fraction: 1 µs trajectory within AF3 ensemble | Fraction: BioEmu ensemble within AF3 ensemble | Fraction: AF3 ensemble within BioEmu ensemble | Fraction: BioEmu ensemble within 1 µs trajectory | Fraction: 1 µs trajectory within BioEmu ensemble |
|---|---|---|---|---|---|---|
| A0A023ED71 | 0.09 | 0.09 | 0.00 | 0.00 | 0.00 | 0.00 |
| A0A023FZT8 | 0.00 | 0.00 | 0.00 | 0.00 | 0.00 | 0.00 |
| A0A060C4D4 | 0.31 | 0.17 | 0.00 | 0.01 | 0.00 | 0.00 |
| A0A060M6L6 | 1.00 | 0.93 | 0.97 | 1.00 | 0.94 | 0.99 |
| A0A060Z1N5 | 0.20 | 0.04 | 0.00 | 0.00 | 0.00 | 0.00 |
| A0A067EZ23 | 0.05 | 0.04 | 0.00 | 0.00 | 0.00 | 0.00 |
| A0A067Q0E9 | 0.09 | 0.09 | 0.00 | 0.00 | 0.00 | 0.00 |
| A0A094IWU4 | 0.00 | 0.00 | 0.00 | 0.00 | 0.00 | 0.00 |
| A0A0A0J3U8 | 0.00 | 0.00 | 0.00 | 0.00 | 0.00 | 0.00 |
| A0A0J7JCP7 | 0.00 | 0.00 | 0.00 | 0.00 | 0.00 | 0.00 |



**Figure S1. Conformational sampling shows limited overlap between simulation approaches for nine of ten UniProt proteins.** Conformational sampling analysis was performed for 10 proteins randomly selected from filtered UniRef50 database (see Methods). For nine proteins, few AF3- and BioEmu-initialized ensemble snapshots fall within the region explored by the single 1 µs trajectory (ensemble within single trajectory: 0-0.31 overall). Similarly, only few long trajectories’ snapshots are explored by the ensemble trajectory (single trajectory within ensemble: 0-0.17). The exception is A0A060M6L6 (fluoride-specific ion channel FluC), a transmembrane protein for which all three approaches explore the same region (0.93-1.00). This finding is likely because the nine proteins with poor overlap have substantial disordered regions that lead to a much broader conformational ensemble such that the AF3 sampling is likely insufficient.

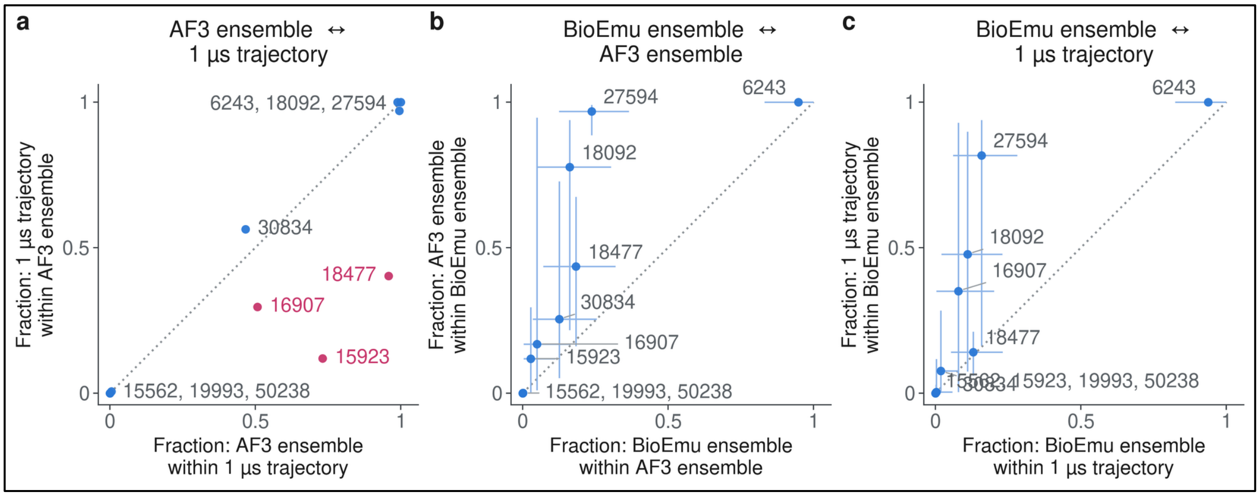


**Figure S2. BioEmu-initialized ensemble’s broader conformational sampling is preserved when ensemble size is matched to AF3.** To control for BioEmu-initialized ensemble’s large ensemble members (25-50 vs 10 AF3-initialized ensembles), 1000 random subsets of 10 ensemble were drawn per protein, without replacement, and the conformational sampling analysis from Fig. 1c-e was repeated. Subsampled BioEmu-initialized ensembles still sampled broader conformational space than the AF3 ensemble and the single 1 µs trajectory. Lines indicate 90% confidence intervals, and points indicate median over 1000 subsets. AF3-initialized ensembles remain fixed.

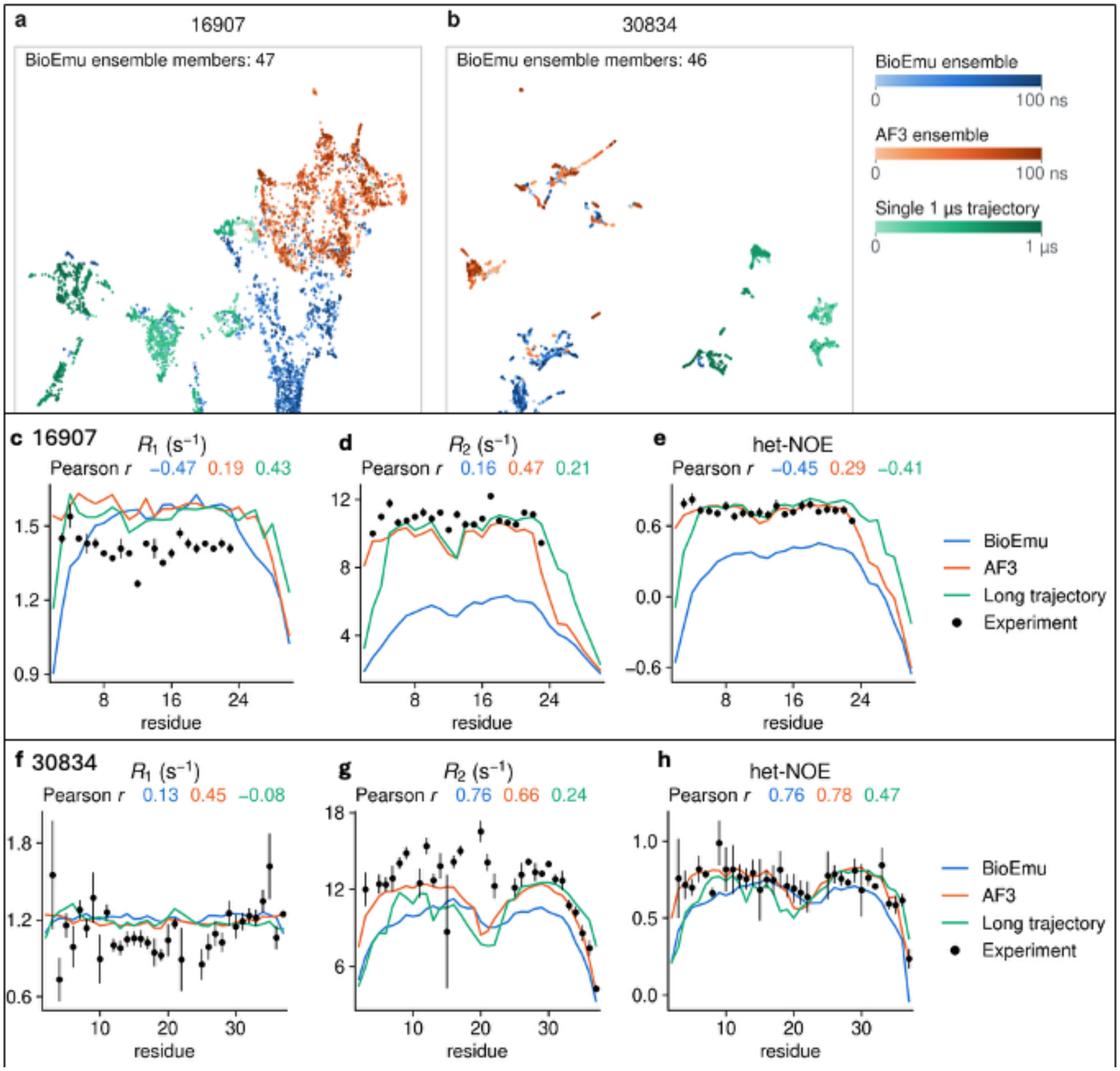



**Figure S3. BioEmu-initialized ensemble overestimates backbone flexibility for one of two micelle-characterized membrane proteins.** BMRB 16907 and 30834 were characterized in micelles in NMR experiments but were simulated in water. As $\tau_c$ was estimated from experimental $R_2/R_1$ (see Methods), micelle-scale overall tumbling is accounted for, but internal motions are calculated in aqueous solution. (a-b) Conformational sampling shows that the three methods explore largely distinct regions in both proteins. (c-e) For 16907, the BioEmu-initialized ensemble predicts lower $R_2$ (~5-6 vs ~11 $s^{-1}$) and Het-NOE (~0.3-0.4 vs ~0.7) than experiment, indicating a more flexible ensemble than experimentally observed. AF3-initialized ensemble and the single 1 µs trajectory match experimental $R_2$ and Het-NOE magnitudes but have low Pearson r for Het-NOE (0.29 and -0.41) because experimental values show little variation. (f-h) For 30834, BioEmu- and AF3-initialized ensembles reproduce $R_2$ (Pearson r = 0.76, 0.66) and Het-NOE (0.76, 0.78) comparably to the median across proteins (Fig. 2), while the single trajectory performs worse (0.24, 0.47).

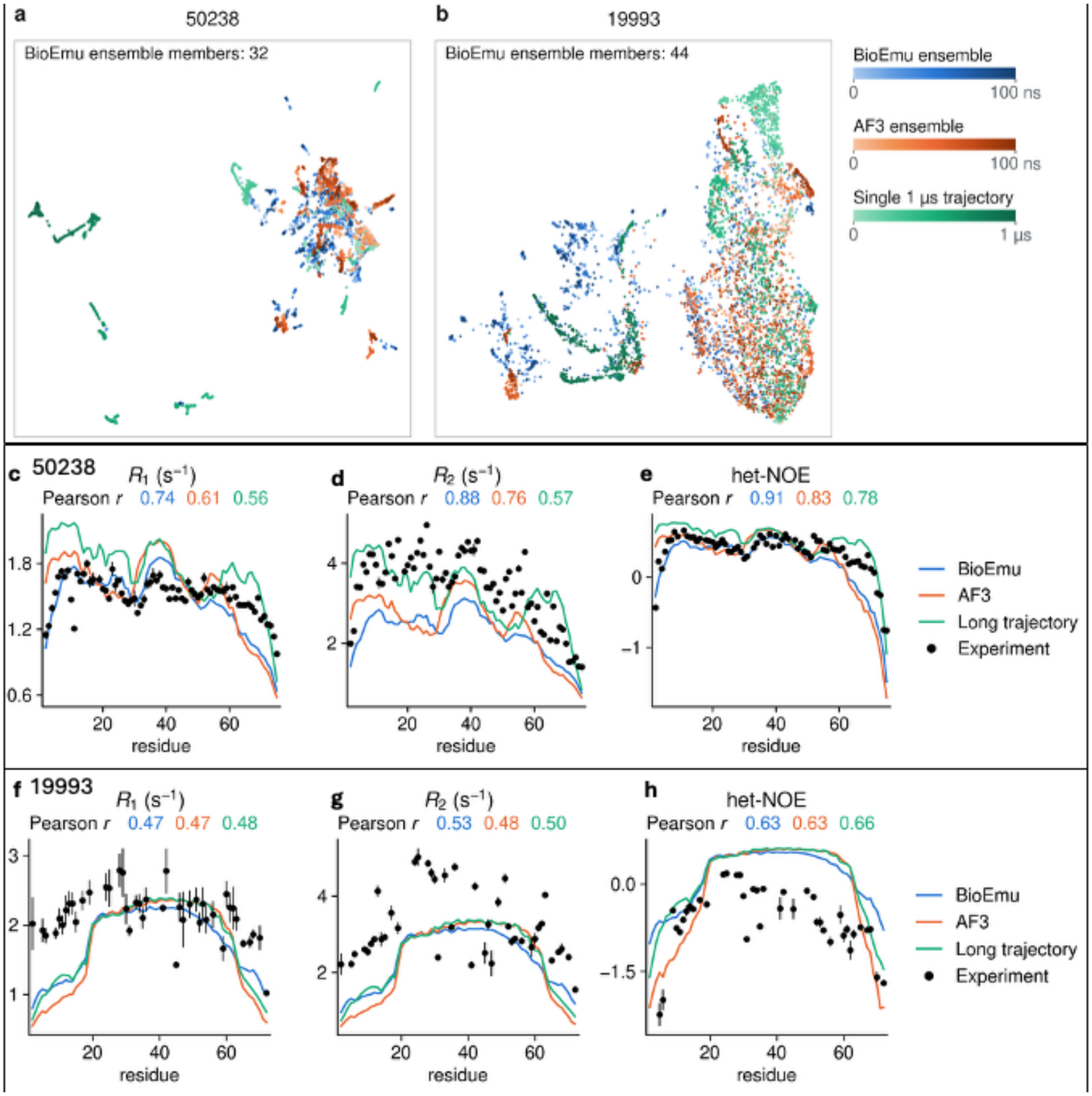


**Figure S4. Simulations reproduce relaxation for a protein with a disordered tail similarly.** (a-b) Conformational sampling of BioEmu-initialized ensemble, AF3-initialized ensemble, and single 1 μs trajectory, as in Fig. 1. For 50238, BioEmu- and AF3-initialized ensembles explore overlapping regions, while the single trajectory explores separate regions. For 19993, all three methods overlap in the largest explored region. To reproduce relaxation for 50238 (c-e), all three methods capture the flexible C-terminal tail, with the BioEmu-initialized ensemble showing the highest agreement (Pearson r = 0.74, 0.88, 0.91 for $R_1$, $R_2$, Het-NOE). All three methods underestimate $R_2$ (~2.5-3 vs ~3.5-4.5 $s^{-1}$). For 19993, all three methods perform similarly (Pearson r = 0.47-0.66).

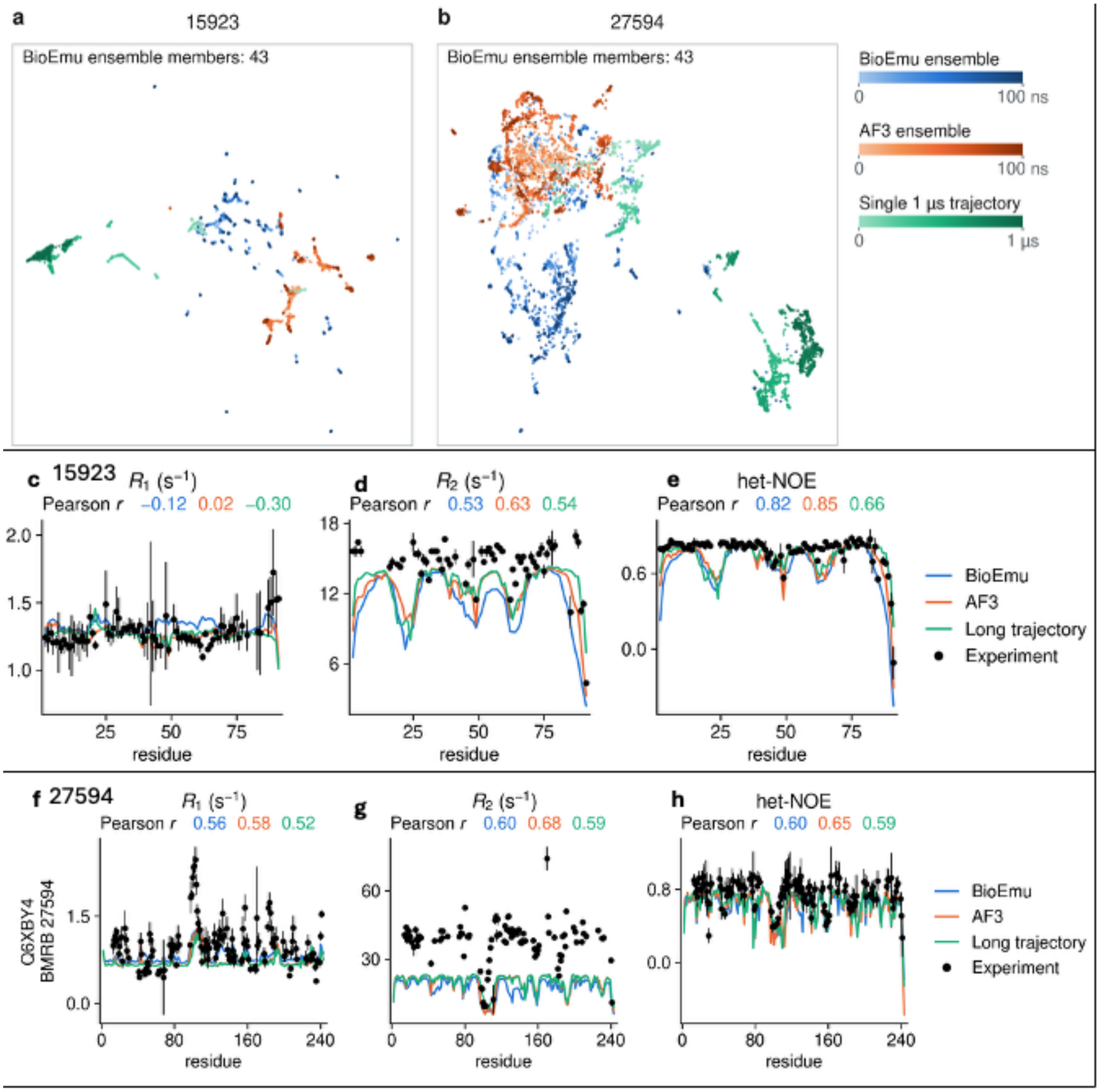


**Figure S5. Ensemble methods better reproduce Het-NOE for an oligomeric protein, while $R_2$ is underestimated by all methods for a heterodimeric complex.** BMRB 15923 ($Ca^{2+}$-bound S100B, homodimer) and 27594 (CsuC, in complex with CsuA/B) were experimentally characterized as oligomers but were simulated as single chains. (a-b) Conformational sampling of BioEmu-initialized ensemble, AF3-initialized ensemble, and single 1 µs trajectory. For 15923, the three methods explore distinct regions. For 27594, BioEmu- and AF3-initialized ensembles overlap, while the single trajectory starts near the ensembles and moves to a separate region over time. For 15923 (panels c-e), BioEmu- and AF3-initialized ensembles reproduce Het-NOE (Pearson r = 0.82, 0.85) better than the single trajectory (0.66), and all three methods are comparable for $R_2$ (0.53-0.63). $R_1$ is poorly correlated for all methods (Pearson r = -0.30 to 0.02), although predicted magnitudes match experiment. For 27594 (panels f-h), all three methods are comparable (Pearson r = 0.52-0.68), but $R_2$ is underestimated across all residues (~20 vs ~40 $s^{-1}$), which may reflect an underestimated $\tau_c$ for this complex.

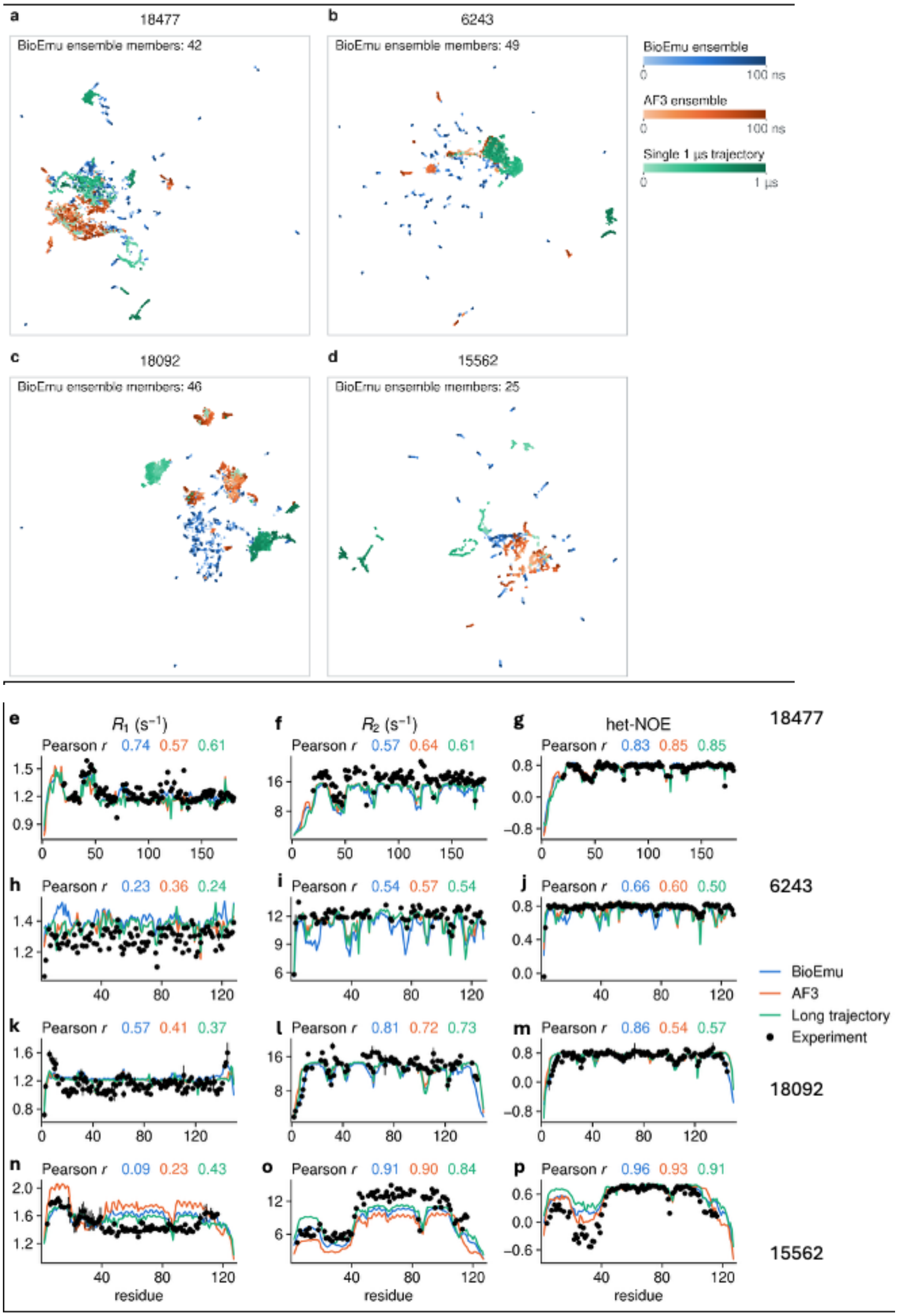


**Figure S6. All three methods perform comparably for ordered soluble proteins, with ensemble methods more accurate for Het-NOE in some proteins.** (a-d)

Conformational sampling of BioEmu-initialized ensemble, AF3-initialized ensemble, and single 1 µs trajectory for BMRB 18477, 6243, 18092, and 15562. BioEmu- and AF3-initialized ensembles partially overlap, while the single trajectory explores additional, separate regions. Predicted and experimental $R_1$, $R_2$, and Het-NOE are shown for 18477 (e-g), 6243 (h-j), 18092 (k-m), and 15562 (n-p). For 18477, all three methods are comparable (Pearson r = 0.57-0.85). For 6243 and 18092, the BioEmu-initialized ensemble best reproduces Het-NOE (Pearson r = 0.66 and 0.86, vs 0.50-0.60 and 0.54-0.57 for the other methods). For 15562, all three methods reproduce $R_2$ and Het-NOE with high accuracy (Pearson r = 0.84-0.96) but predict higher Het-NOE than experiment at residues ~25-40. $R_1$ is the least accurately predicted observable across proteins (Pearson r = 0.09-0.74).
